# Reversible kilohertz-frequency nerve block slows tumor growth in a mouse model of pancreatic cancer

**DOI:** 10.64898/2026.12.11.773207

**Authors:** Emma K. Brunton, Aeson Chang, Laura Mediavilla, Sagnik Middya, Ryan Gillis, Evelyn Tai, Lawrence Coles, Tanmay Burde, Dominika Kazieczko, Ben Woodington, Reza Sanaei, Jake P. Stroud, Jason A. Miranda, Sophie Payne, Elise Jenkins, Erica K Sloan

## Abstract

Pancreatic ductal adenocarcinoma (PDAC) remains difficult to treat with a 5-year survival rate of 12%, highlighting the need for new therapeutic approaches. The sympathetic nervous system promotes pancreatic cancer progression, but whether this neural pathway can be targeted using bioelectronic interventions remains unknown. Here, we investigated whether kilohertz-frequency alternating current (KHFAC) could block conduction of evoked compound action potentials in the pancreatic sympathetic nerve and alter tumor growth. We first established electrical parameters that enabled reversible suppression of pancreatic nerve conduction, then developed an implantable device to deliver KHFAC in an orthotopic mouse model of PDAC. Application of KHFAC over a 13-day period was associated with reduced tumor growth compared with sham treatment (overall treatment effect, P = 0.028). Reduced tumor growth was also observed in mice that received gemcitabine. These findings provide proof of concept that direct electrical modulation of tumor-associated sympathetic nerves can influence pancreatic cancer progression and support further investigation of bioelectronic approaches as a complement to conventional cancer treatment.

## INTRODUCTION

Pancreatic ductal adenocarcinoma (PDAC) is among the most lethal human malignancies (*1*). Most patients present with disease that cannot be surgically resected, and even when resection is possible, recurrence is common (*2*). Systemic treatment can delay progression, but durable disease control remains uncommon (*3*). These limitations highlight a need to identify additional, therapeutically modifiable regulators of PDAC progression.

The peripheral nervous system is emerging as a modifiable regulator of cancer progression, including PDAC (*4–7*). The pancreas receives autonomic and sensory innervation that controls its normal vascular, metabolic and secretory functions (*8*). In PDAC, neural changes are evident early in disease, and experimental disruption of neural signaling can alter tumor initiation, growth and progression (*4–6*, *9–12*). Catecholaminergic neurotransmitter release from sympathetic nerves can promote PDAC progression through β-adrenergic signaling in tumor cells as well as stromal and immune cells within the tumor microenvironment (*4*, *5*). Genetic, surgical and pharmacological approaches that reduce sympathetic β- or α-adrenergic signaling have suppressed tumor progression in preclinical models, both alone and in combination with chemotherapy (*4–6*, *13*). Together, these studies identify sympathetic neural signaling as a functionally important regulator of PDAC progression.

Existing approaches to disrupt neural signaling in PDAC have limitations that may restrict their therapeutic application. Surgical denervation interrupts neural pathways involved in normal metabolic and physiological regulation, whereas systemic blockade of adrenergic signaling can produce effects across multiple organs, including modulating heart rate and circulating renin levels (*8*, *14*). Local electrical block could provide an alternative approach, allowing neural activity to be reversibly suppressed and the degree and duration of blockade to be adjusted.

Kilohertz-frequency alternating current (KHFAC) can reversibly interrupt the conduction of evoked compound action potentials (ECAPs) in peripheral nerves (*15*, *16*). It has been used previously to locally and reversibly modulate signaling in the sciatic and vagus nerves, with the efficacy of the block dependent on the electrical parameters applied (*17*, *18*). However, KHFAC has not been explored as a means of targeting cancer-relevant peripheral neural signaling. Whether it can be applied to small sympathetic nerves that innervate the pancreas and whether chronic delivery of KHFAC to this nerve can alter pancreatic tumor progression remain unknown.

Here, we assessed whether pancreatic tumor growth can be modified by local and reversible blockade of the pancreatic nerve that travels with the superior mesenteric artery (*19*, *20*). We first established stimulation parameters that produce reversible KHFAC-mediated suppression of pancreatic nerve conduction, then developed an implantable system for chronic delivery of KHFAC and evaluated its effect on orthotopic PDAC progression, both alone and during standard of care treatment with gemcitabine. The findings provide proof-of-principle that tumor-associated sympathetic neural signaling can be targeted directly using bioelectronic intervention.

## RESULTS

### Defining KHFAC parameters for reversible blockade of the pancreatic nerve

To determine whether conduction through the pancreatic nerve could be reversibly controlled, a thin film nerve cuff was developed that contained three electrode pairs. A stimulating electrode pair was positioned proximally along the sympathetic nerve toward the superior mesenteric and celiac ganglia, a blocking pair was positioned centrally, and a recording pair was distal towards the pancreas (Figure 1A). Charge balanced biphasic stimulation pulses ECAPs that were recorded distal to the blocking site (Figure 1B,C). Increasing the stimulation current increased ECAP amplitude until the response reached a plateau (Figure 1C-E). Following cessation of KHFAC, ECAP amplitudes recovered towards pre-block levels, demonstrating that suppression of neural conduction was reversible (Figure 1C).

**Figure 1.**
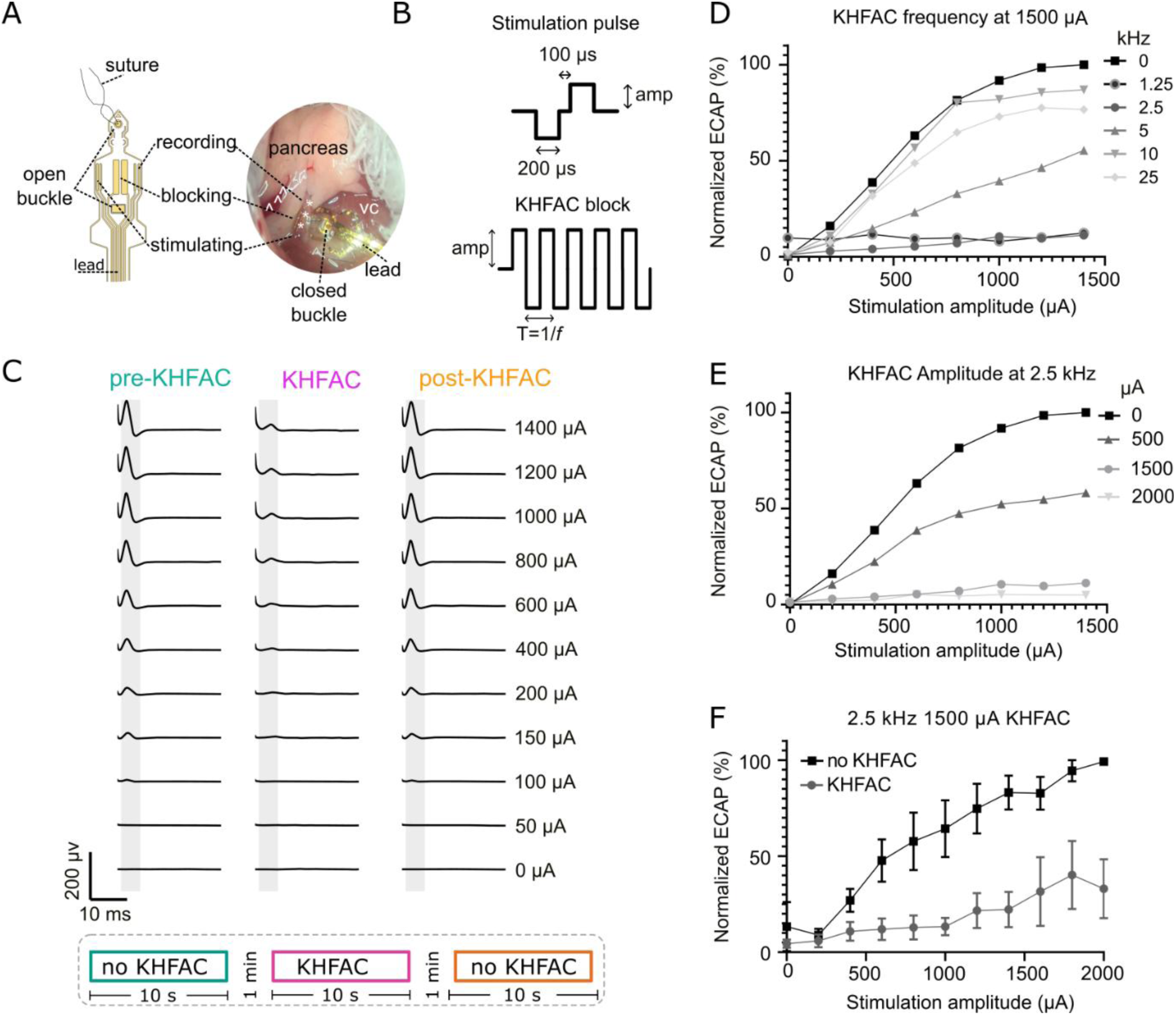
KHFAC reversibly suppresses conduction in the pancreatic nerve. (**A**) Schematic of the thin-film electrode cuff used for acute electrophysiology (left) and photograph of the cuff positioned around the pancreatic nerve and superior mesenteric artery (right). *: superior mesenteric artery, ^: portal vein, VC: vena cava. (**B**) Waveforms used to evoke compound action potentials (ECAPs; top) and deliver KHFAC conduction block (lower). Stimulation was delivered using charge-balanced biphasic pulses (200 µs pulse width, 100 µs interphase interval), and KHFAC was delivered as a charge-balanced square wave. KHFAC pulse duration (*T)* = 1 / frequency of the stimulation. Amp: current amplitude. (**C**) Representative ECAP recordings before, during, and after KHFAC delivery (block) across increasing stimulation amplitudes. Lower panel: Recordings were obtained sequentially under no-block, block, and no-block conditions (21 recordings for 10 s each). Panels C-E show a representative recording from one animal with stimulation amplitudes tested up to 1400 µA only; each parameter was evaluated in 2-4 mice. (**D**) Representative effect of KHFAC frequency (1.25-25 kHz) on normalized ECAP amplitude at a fixed KHFAC amplitude of 1500 µA . (**E**) Representative effect of KHFAC peak current amplitude (0-2000 µA) on normalized ECAP amplitude at a fixed frequency of 2.5 kHz. (**F**) Normalized ECAP amplitude with and without KHFAC delivery at 2.5 kHz and 1500 µA (mean ± SEM; *n* = 4; Estimated mean difference −29.71, 95% CI −52.24 to −7.17; mixed-effects: *F*(1,6) = 10.40, *P* = 0.018). ECAPs were normalized to the largest ECAP amplitude recorded in the test set under no-block conditions, or the subsequent no-block recording under block conditions.

Several observations supported the interpretation that the recorded ECAP represents neural activity rather than stimulation artefact. Reversing the polarity of the stimulation pulse reversed the stimulus artefact without altering the ECAP polarity (Supplementary Figure 1A). The evoked response contained a positive peak (*p1*) at approximately 4 ms after stimulation, followed by a negative peak (*n2*) at approximately 5 ms, corresponding to estimated conduction velocities of 0.3-0.5 m/s (Supplementary Figure 1A). These velocities are consistent with conduction in unmyelinated C-fibers, which comprise much of the sympathetic input carried by the pancreatic nerve. Additionally, the cuffed nerve was isolated and immunostained for tyrosine hydroxylase, which confirmed the presence of catecholaminergic fibers adjacent to CD31-positive vasculature (Supplementary Figure 1C).

We next examined how KHFAC frequency and amplitude influenced suppression of neural conduction. With KHFAC amplitude held constant at 1500 µA, suppression of ECAP amplitude was greatest at lower frequencies (1.25 and 2.5 kHz), whereas 10 and 25 kHz produced little suppression (Figure 1D). At a fixed frequency of 2.5 kHz, increasing KHFAC amplitude progressively reduced the normalized ECAP amplitude, with suppression approaching a maximum at 1500 µA (Figure 1E). Application of KHFAC at 2.5 kHz and 1500 µA significantly reduced the ECAP amplitude compared with the no-block condition (REML mixed-effects analysis, *F*(1, 6) = 10.40, *P* = 0.018; Figure 1F).

These experiments demonstrate that KHFAC can reversibly suppress pancreatic nerve conduction, with the degree of suppression dependent on KHFAC frequency and amplitude. For subsequent tumor progression studies, we selected 2.5 kHz and 1500 µA to balance effective suppression of nerve conduction with low power requirements, which enabled continuous KHFAC delivery using batteries replaced every 24 hours.

### KHFAC delivery to the pancreatic nerve slows pancreatic tumor growth

We next investigated whether chronic delivery of KHFAC to the pancreatic nerve could alter pancreatic tumor growth. Mice were implanted with a nerve cuff around the pancreatic nerve at the time of orthotopic tumor implantation, and KHFAC delivery was initiated two days later to allow a period of postoperative recovery before starting therapy (Figure 2A, B). Tumor growth was monitored longitudinally using bioluminescence imaging (Figure 2C). Mice that received KHFAC showed lower tumor bioluminescence than sham-treated mice (implanted with a nerve cuff and shoulder port but receiving no KHFAC) over the course of the experiment (treatment effect, *P* = 0.028; Figure 2C-E). The largest difference was observed on day 8 of tumor growth (after 6 days of KHFAC delivery), when tumor bioluminescence was approximately 80% lower in the KHFAC group (*P* = 0.011; Figure 2F).

**Figure 2.**
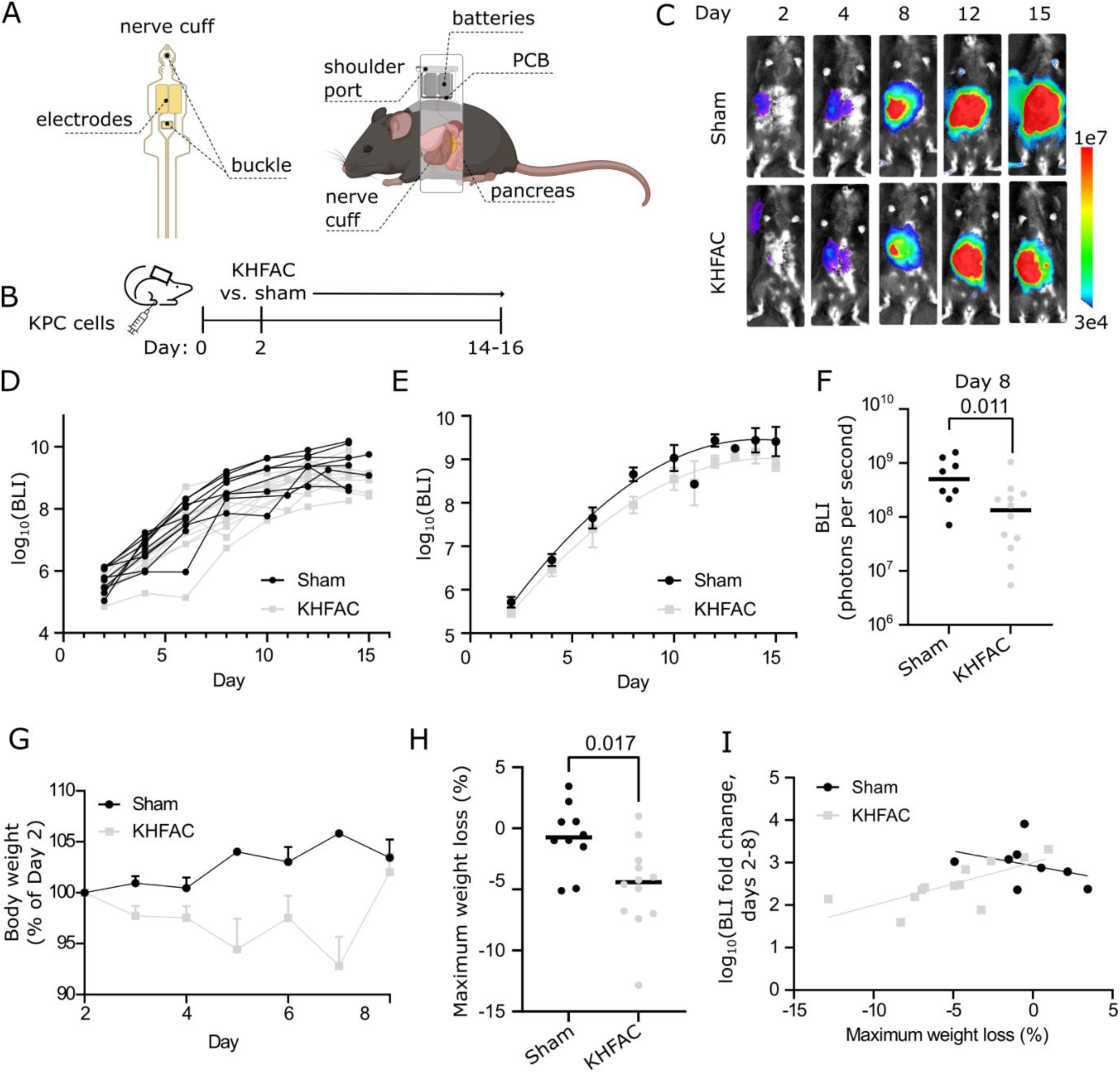
Chronic KHFAC delivery to the pancreatic nerve reduces pancreatic tumor growth. (**A**) Custom nerve cuff designed to surround the pancreatic nerve and superior mesenteric artery (left), and the implantable system with shoulder port containing the printed circuit board (PCB) and batteries (right). (**B**) Experimental timeline: device and tumor cells were implanted on day 0, KHFAC delivery commenced on day 2, and bioluminescence imaging occurred every 2-4 days. (**C**) Representative bioluminescence images from sham-treated and KHFAC-treated mice. (**D,E**) Individual (**D**) and mean (**E**) log₁₀-transformed tumor bioluminescence (BLI) over time (sham, *n* = 10; KHFAC, *n* = 12). Mixed-effects analysis: estimated mean difference, sham minus KHFAC: 0.489 log₁₀ units, 95% CI 0.058-0.919, *P* = 0.028, effect of time (*P* < 0.001), no significant treatment × time interaction (*P* = 0.138). Lines in E show second-order polynomial fits. (**F**) Tumor bioluminescence on day 8 (ratio of geometric means = 0.197, 95% CI 0.059-0.653; two-tailed lognormal Welch’s *t*-test, *P* = 0.011; sham, *n* = 8; KHFAC, *n* = 12). (**G**) Body weight relative to treatment initiation (day 2). (**H**) Maximum body weight loss between days 3 and 8, expressed relative to day 2, with weight loss shown as negative values (sham, *n* = 10; KHFAC, *n* = 12; two-tailed Mann-Whitney *U* test, *U* = 24, *P* = 0.017). (**I**) Relationship between maximum body weight loss and log₁₀-transformed tumor bioluminescence fold change from day 2 to day 8. Linear regression: KHFAC-treated mice: (slope = 0.100, *R*^2^ = 0.519, *P* = 0.008, *n* = 12), sham-treated mice (slope = -0.069, *R*^2^ = 0.124, *P* = 0.392, *n* = 8).

KHFAC delivery was associated with greater body weight loss than sham treatment in the first six days of treatment (Figure 2G, H), although this difference was not sustained at later time points. Because this early period also coincided with the greatest difference in tumor bioluminescence between groups, we examined the relationship between weight loss and tumor growth over the same interval. Within the KHFAC-treated group, mice with greater weight loss showed reduced tumor growth, as measured by a smaller increase in tumor bioluminescence between days 2 and 8 (Figure 2I; *R*^2^ = 0.52, *P* = 0.008). This association was not observed in sham-treated mice (Figure 2I; *R*^2^ = 0.124, *P* = 0.392). Weight loss has been similarly reported following chemical sympathectomy (Gutierrez-Leal et al., 2024), consistent with the possibility that the weight loss observed here may reflect a physiological response to altered nerve activity.

If weight loss reflects neural target engagement, mice with less weight loss may have experienced less effective nerve blockade. We therefore performed an exploratory post hoc analysis to investigate whether variation in this physiological response might influence the observed effects of KHFAC on tumor growth. This analysis excluded the two KHFAC-treated mice with the least weight loss (magnitude of weight loss more than one standard deviation below the group mean). In the full cohort, longitudinal mixed-effects analysis identified an overall treatment effect but no significant treatment × time interaction (*P* = 0.138). Following exclusion of these two mice, the treatment × time interaction was significant (mixed effects model, *F*(10, 89.53) = 2.18, *P* = 0.026), indicating a difference in tumor growth trajectories between sham-treated and KHFAC-treated mice in this restricted analysis. These exploratory findings raise the possibility that variation in the effectiveness of neural modulation contributed to differences in tumor growth between animals.

To assess electrical delivery during chronic KHFAC treatment, voltage waveforms were recorded across the implanted electrodes at each imaging session. On the day of KHFAC treatment initiation (day 2), the waveforms were consistent with the intended electrical output (Supplementary Figure 2A). However, by day 4, waveform clipping was observed in some mice, indicating that the device had reached the voltage compliance limit. In vitro testing demonstrated that similar waveform clipping occurred when electrical resistance was increased, resulting in reduced current delivery (Supplementary Figure 2B, C). These findings suggest that the implanted device may not have maintained the intended current of 1500 µA throughout treatment. Because current delivery and nerve conduction were not measured directly during chronic implantation, the extent and duration of functional nerve blockade could not be determined.

Together, these findings demonstrate that chronic KHFAC delivery to the pancreatic nerve reduced tumor growth compared with sham treatment, despite evidence that the intended current may not have been maintained throughout the experiment. Further work is needed to establish how the degree and duration of neural modulation influences tumor growth.

### KHFAC delivery to the pancreatic nerve during gemcitabine treatment

Gemcitabine is a chemotherapy drug commonly used to treat pancreatic cancer (*23*). Therefore, we next investigated whether KHFAC delivery to the pancreatic nerve could alter tumor growth in mice that received gemcitabine. Following orthotopic tumor implantation, KHFAC delivery was initiated 2 days after orthotopic tumor implantation, and gemcitabine was initiated on day 4 to allow postoperative recovery before systemic chemotherapy (Figure 3A). Comparing KHFAC-treated and sham-treated mice receiving the same chemotherapy regimen, allowed us to assess the effects of electrical intervention while controlling for device implantation and the associated surgical procedures.

**Figure 3.**
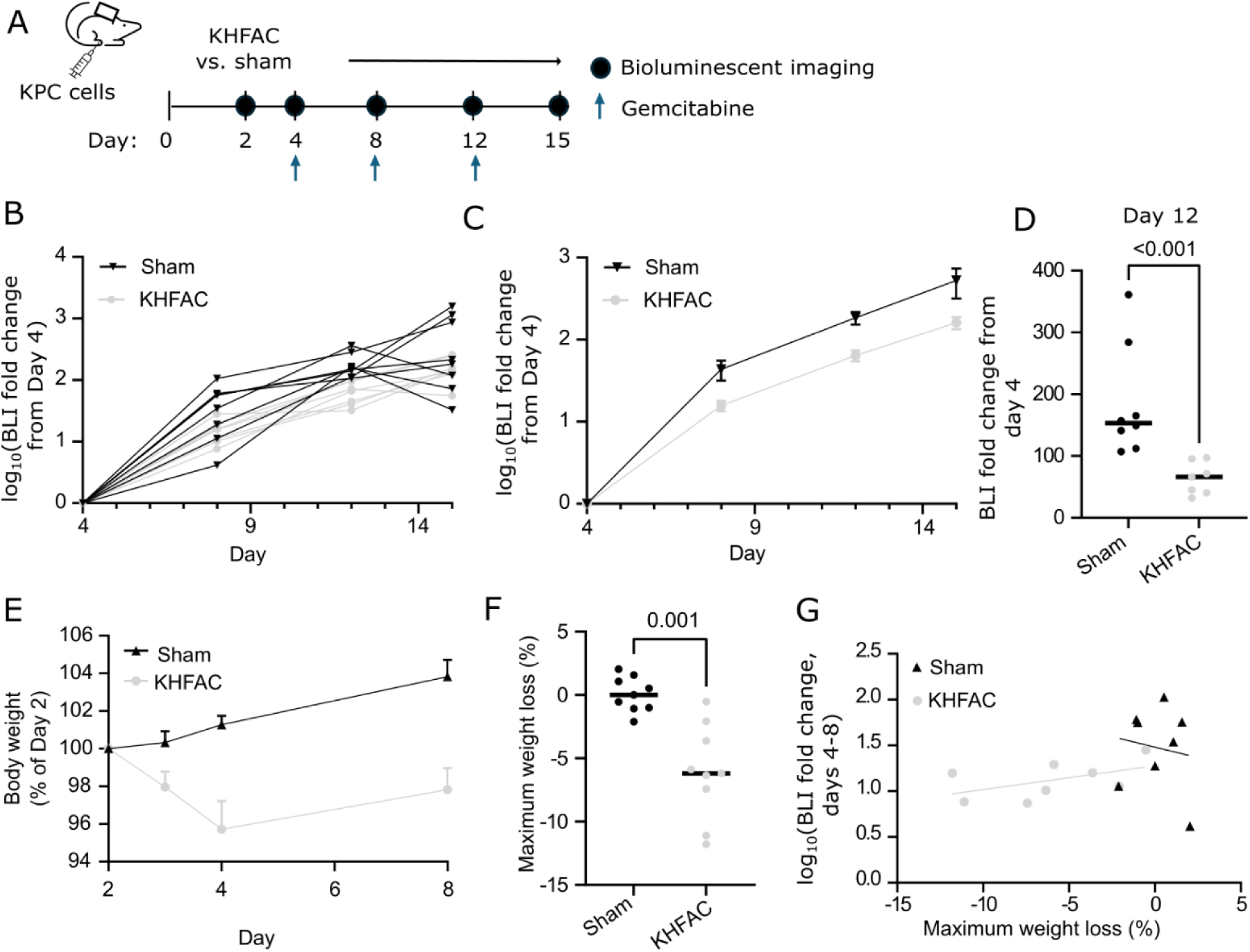
KHFAC delivery to the pancreatic nerve reduces tumor bioluminescence in mice receiving gemcitabine. (**A**) Experimental timeline showing orthotopic tumor implantation and device placement on day 0, initiation of KHFAC delivery on day 2, and gemcitabine administration on days 4, 8 and 12. (**B,C**) Individual (**B**) and mean (**C**) log₁₀-transformed tumor bioluminescence (BLI) fold change relative to day 4 (*n* = 8 per group). Mixed effects analysis identified significant effects of time (*P* < 0.001) and treatment (*P* = 0.017), but no significant treatment × time interaction ( *P* = 0.192). (**D**) Day 12 tumor BLI fold change relative to day 4 (Geometric mean_(Sham vs. KHFAC)_: 169-fold vs. 59-fold; ratio of means KHFAC/Sham = 0.35, 95% CI 0.217-0.568; two-tailed log-normal Welch’s *t*-test, *P* < 0.001; sham, *n* = 8; KHFAC, *n* = 7). (**E**) Body weight relative to treatment initiation (day 2). (**F**) Maximum body weight loss between days 3 and 8, expressed relative to day 2 with weight loss shown as negative values (sham, *n* = 9; KHFAC, *n* = 9; two-tailed exact Mann–Whitney *U* test, *U* = 5, *P* = 0.001). (**G**) Relationship between maximum body weight loss and log₁₀-transformed bioluminescence (fold change from day 4 to day 8). No significant association was detected in either group (linear regression: KHFAC, slope = 0.026, *R*^2^ = 0.265, *P* = 0.191; sham, slope = -0.046, *R*^2^ = 0.020, *P*= 0.736; *n* = 8 per group).

Mice receiving KHFAC showed reduced tumor growth, as measured by a lower fold change in tumor bioluminescence relative to day 4, than sham-treated mice over the subsequent observation period (Figure 3B-C; treatment effect, *P* = 0.017). The largest difference was observed at day 12 after tumor cell injection, when the mean fold change was ∼65% lower in KHFAC-treated mice than sham-treated mice (Figure 3D; *P* < 0.001). As observed in mice not receiving chemotherapy (Figure 2), KHFAC delivery was associated with greater body weight loss than sham treatment (Figure 3E, F). However, the extent of weight loss was not significantly associated with a change in tumor bioluminescence in either group (Figure 3G).

### Device implantation is associated with increased pancreatic tumor growth

Device implantation involves surgical manipulation of the local tissue environment, which could influence tumor progression. To investigate this possibility, we compared tumor growth in sham-implanted mice with mice without device implantation. To model the treatment context all mice received gemcitabine, and tumor growth was monitored longitudinally using bioluminescence imaging (Figure 4A,B).

**Figure 4.**
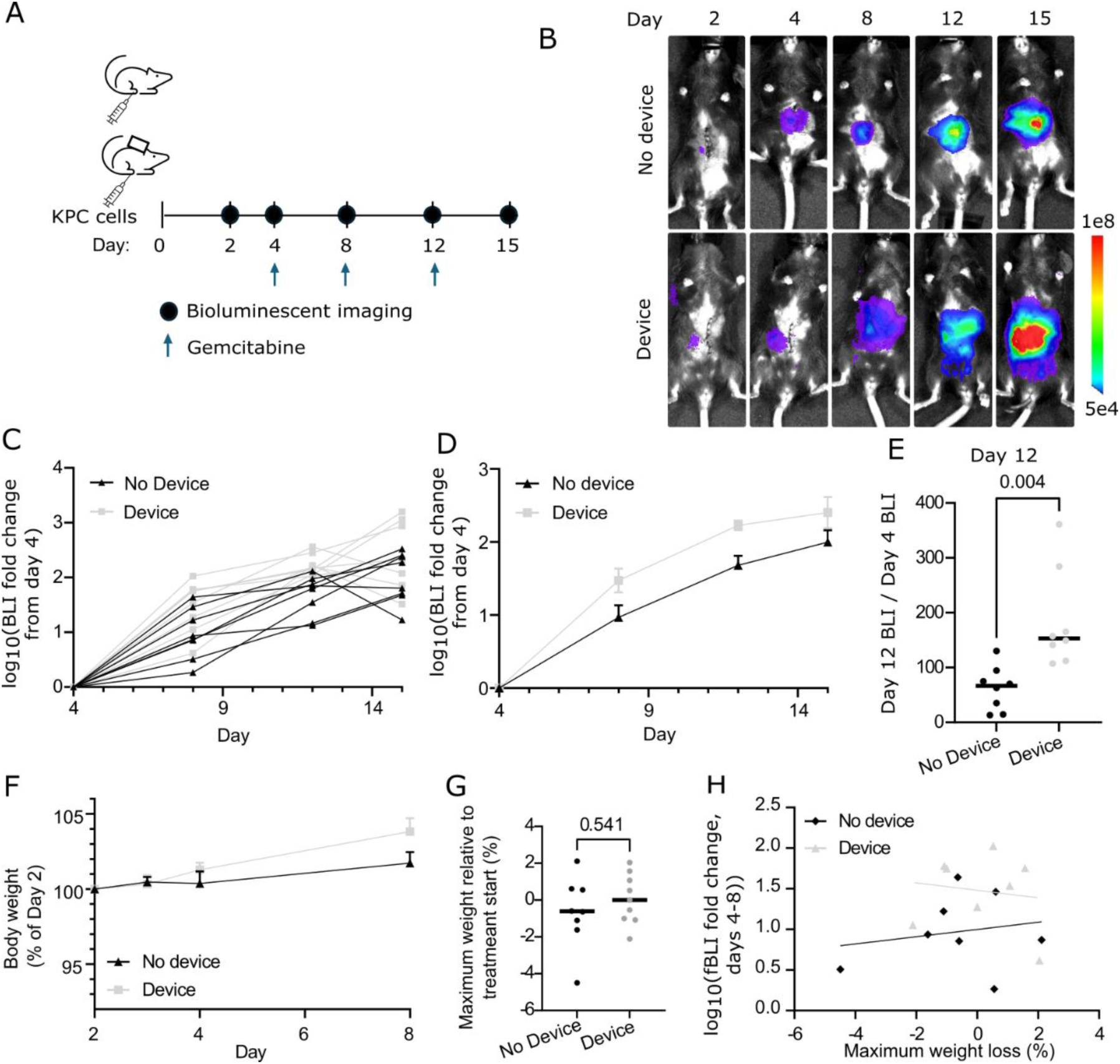
Device implantation is associated with increased pancreatic tumor bioluminescence in mice receiving gemcitabine. (**A**) Experimental timeline. Orthotopic tumor and device implantation on day 0, followed by gemcitabine administration and bioluminescence imaging. (**B**) Representative bioluminescence images from mice administered gemcitabine with or without an inactive implanted device. (**C,D**) Individual (**C**) and mean (**D**) log₁₀-transformed tumor bioluminescence (BLI)(fold change relative to day 4)(*n* = 8 per group). Repeated measures two-way ANOVA identified significant effects of device implantation (*F*(*1,14*) = 10.99, *P* = 0.0051) and time (*F(2.12,29.64)* = 118.8, *P* < 0.001), but no significant device × time interaction (*F(2.12,29.64)* = 1.91, *P* = 0.1647). (**E**) The relative fold change in tumor bioluminescence on day 12 (normalized to day 4). Geometric mean_(no device vs. device)_: 48-fold vs. 169-fold; ratio of geometric means, no device/device = 0.28, 95% CI 0.13–0.60; two-tailed log-normal Welch’s *t*-test, *P* = 0.004; *n* = 8 per group). (**F**) Body weight relative to day 2. (**G**) Maximum body weight change between days 3 and 8, expressed relative to day 2 (no device, *n* = 8; device, *n* = 9; two-tailed exact Mann-Whitney *U* test, *U* = 29, *P* = 0.541). (**H**) Relationship between maximum body weight change and log₁₀-transformed bioluminescence fold change from day 4 to day 8. No significant association was detected in either group (linear regression: no device, slope = 0.045, *R*^2^ = 0.036, *P* = 0.655; device, slope = -0.046, *R*^2^ = 0.020, *P* = 0.736; *n* = 8 per group).

Mice with implanted devices showed a greater fold change in tumor bioluminescence relative to day 4 than mice without devices. (Figure 4C,D; group effect, *P* = 0.005). The largest difference was observed on day 12, when the geometric mean increase in tumor bioluminescence was ∼3.5-fold higher in mice with an implanted inactive device (Figure 4E; *P* = 0.004). Device implantation was not associated with a significant change in body weight (Figure 4F,G), and no significant relationship was observed between body weight change and tumor bioluminescence in either group (Figure 4H). These findings indicate that surgical implantation of an inactive device was associated with increased pancreatic tumor progression in gemcitabine-treated mice, independently of KHFAC delivery.

## DISCUSSION

These findings provide initial proof-of-concept evidence that pancreatic tumor growth can be influenced by bioelectronic intervention targeting sympathetic nerve conduction. Chronic delivery of kilohertz-frequency alternating current (KHFAC) to the pancreatic nerve reduced tumor growth in an orthotopic mouse model of PDAC, including in mice receiving gemcitabine chemotherapy. This extends previous work in which sympathetic activity or β-adrenergic signaling was manipulated pharmacologically, chemically, or surgically (*4–6*), by demonstrating that elecrtical modulation of a cancer-relevant neural pathway can also influence tumor growth. Importantly, our findings demonstrate that conduction in a sympathetic nerve can be directly and reversibly suppressed using an electrical intervention, opening up a potential new therapeutic approach.

The acute electrophysiology studies demonstrated that the efficacy of nerve block depended on the electrical parameters that were applied (Figure 1). Similar frequency-dependent effects have been reported in the abdominal vagus nerve (*18*). The pancreatic nerve is expected to contain unmyelinated postganglionic sympathetic fibers, consistent with tyrosine hydroxylase (TH) immunoreactivity (Supplementary Fig 1). Similarly, the abdominal vagus is predominantly composed of unmyelinated fibers (*24*), which may contribute to the similar frequency dependence found here. Recent work has demonstrated that stimulation of the subdiaphragmatic vagus nerve can suppress pancreatic tumor growth and metastasis, accompanied by changes in tumor innervation and immune responses (*9*). Together, these findings demonstrate that distinct autonomic pathways can be targeted using bioelectronic approaches to influence pancreatic cancer progression. Whereas vagal stimulation likely engages parasympathetic pathways, our study extends this approach to direct suppression of conduction in a predominantly sympathetic nerve.

The finding that tumor progression was negatively impacted in mice implanted with an inactive device, despite receiving the same chemotherapy, may suggest that the surgical procedure, local tissue manipulation, or the presence of the implanted device may influence tumor progression. Surgical injury and tissue inflammation can alter neuroendocrine and immune signaling, providing potential pathways through which these procedures might affect the tumor microenvironment (*25*). Although the mechanisms remain to be established, these findings highlight the importance of understanding how surgical and physiological perturbations influence tumor progression. These findings also raise the possibility that targeting neural pathways further from the tumor could reduce the local effects of device implantation. Future studies should therefore consider whether more proximal neural targets can achieve comparable effects on pancreatic tumor growth while minimizing surgical manipulation of the tumor-associated tissue environment.

KHFAC delivery resulted in greater body weight loss than sham treatment, and within the KHFAC-treated group, the magnitude of weight loss was associated with reduced tumor bioluminescence. Differences in the magnitude of weight loss among KHFAC-treated mice raise the possibility that physiological responses to electrical modulation varied between animals. However, the mechanism underlying weight loss remains unknown. Reduced food intake could contribute to both weight loss and altered tumor growth, but food and water intake were not monitored in this study. Further work is therefore needed to determine whether weight loss reflects differences in effective nerve blockade, downstream physiological responses, or other consequences of KHFAC treatment.

A key limitation of this study was the stability of electrical delivery during chronic implantation. However, despite evidence that the device may not have maintained the intended current beyond the first few days of treatment, KHFAC delivery reduced pancreatic tumor growth, raising the possibility that an early period of nerve suppression may initiate biological changes that persist even as the current delivery declines. Because nerve conduction was not measured directly during chronic treatment, we could not determine the extent of nerve blockade or how it changed over time. Future studies will need to establish the relationship between delivered current, functional nerve blockade, and tumor growth to determine the degree and duration of nerve suppression required for biological efficacy.

A second limitation is that we have not established how KHFAC delivery changes sympathetic signaling within the tumor, or how these changes influence tumor progression. Although acute electrophysiology demonstrated suppression of nerve conduction, we have not determined whether chronic KHFAC delivery alters sympathetic neurotransmitter availability, tumor innervation, or the activity of neural pathways within the tumor microenvironment; nor have we established which tumor or host cells respond to these changes. Previous studies have implicated sympathetic signaling in pancreatic cancer progression, including effects on tumor cells and the surrounding microenvironment (*4–6*). Further work should therefore examine the consequences of KHFAC delivery for tumor innervation and adrenergic signaling, as well as downstream changes in tumor, immune, and stromal cell populations. Understanding how changes in neural signaling are translated into altered tumor behavior will be important for determining whether the effects of KHFAC are mediated locally within the tumor, through broader physiological responses, or both. These mechanisms will also need to be examined across additional pancreatic cancer models.

Translation of this approach to humans will require consideration of species differences in pancreatic sympathetic anatomy. In mice, the pancreatic nerve lies adjacent to the superior mesenteric artery (*19*, *20*), whereas in humans, pancreatic sympathetic fibers travel through interconnected nerve networks surrounding major abdominal blood vessels, making it more difficult to identify a discrete target for electrical conduction block (*26*). Furthermore, pancreaticoduodenectomy can disrupt portions of the superior mesenteric plexus, meaning that any chronically implanted device would need to target a neural pathway that is preserved following surgery (*27*, *28*). Potential targets include the thoracic splanchnic nerves or proximal branches of the celiac or superior mesenteric plexus, although these structures also contain fibers that supply other abdominal organs and tissues. Identifying an accessible neural target with sufficient pancreatic specificity will therefore be important for clinical translation. Differences in nerve size and composition will also need to be considered when designing electrodes and selecting electrical parameters, as equivalent stimulation parameters do not necessarily produce equivalent neural responses across species (*29*).

Another important consideration for its potential clinical application will be identifying the stage of pancreatic cancer at which targeting sympathetic nerve activity could be most beneficial. Potential applications include unresectable disease, residual disease following surgery, and use alongside standard of care. These settings may differ in the extent to which tumor progression is influenced by sympathetic signaling, and in the neural pathways accessible for intervention. Understanding when and where sympathetic signaling contributes to tumor progression will therefore be important for identifying appropriate clinical applications.

An important advantage of electrical conduction block over permanent denervation is that the degree of nerve blockade can be adjusted or stopped. The acute electrophysiology studies demonstrated that the extent of pancreatic nerve conduction block could be modulated by changing the electrical parameters, with conduction recovering after KHFAC stimulation stopped (Figure 1). In principle, this could allow suppression of neural signaling to be adjusted to achieve tumor control while limiting disruption of normal physiological functions, with stimulation parameters adapted as the tumor progresses. However, the body weight changes observed in this study suggest that the physiological consequences of conduction block will need careful evaluation. Clinical translation will also require reliable chronic electrical delivery and careful consideration of the potential biological effects of device implantation itself.

The growing understanding of peripheral neural pathways as regulators of cancer progression creates new opportunities for therapeutic intervention. Our findings demonstrate that bioelectronic modulation of a cancer-relevant neural pathway can influence tumor growth, providing a foundation for developing interventions that target neural regulation of cancer. This approach could ultimately complement conventional cancer treatments by extending therapeutic strategies beyond the tumor itself to the neural pathways that influence its progression.

## MATERIALS AND METHODS

### Study design

The study investigated whether kilohertz-frequency alternating current (KHFAC) could reversibly suppress conduction in the pancreatic nerve and alter pancreatic tumor growth. The study comprised two experimental stages. First, acute electrophysiology experiments were performed to characterize reversible nerve conduction block and identify KHFAC parameters for subsequent in vivo studies. Second, an implantable device was used to evaluate the effects of chronic KHFAC delivery on tumor progression in an orthotopic mouse model of pancreatic ductal adenocarcinoma, without and with gemcitabine treatment. Mice were randomly allocated to KHFAC or sham treatment, with both groups subject to equivalent device implantation procedures. A separate comparison between sham-implanted and non-implanted mice was used to assess the effects of device implantation. Tumor progression was monitored longitudinally using bioluminescence imaging, with imaging performed blinded to treatment allocation.

### Cuff fabrication

Thin-film nerve cuffs were fabricated using standard microfabrication methods for flexible implantable electrodes. A 3 µm polyimide base layer was spin coated on a silicon wafer, followed by sputter deposition and photolithographic patterning of titanium/gold/titanium electrode traces (20/100/20 nm). A second 3 µm polyimide layer was spin coated for encapsulation, with electrode sites and contact pads opened by reactive ion etching. To reduce impedance and improve charge injection capacity, electrode surfaces were spin coated with poly(3,4-ethylenedioxythiophene): poly(styrenesulfonate) (PEDOT:PSS) using a formulation that included ethylene glycol for conductivity enhancement, dodecylbenzenesulfonic acid and 3-glycidyloxypropyl-trimethoxysilane.

#### Non-recovery array

For acute electrophysiology experiments, a six-electrode cuff containing three electrode pairs was used. The cuff had an inner diameter of 1110 µm and lead-length of 20.9 mm; electrode surface areas were 0.116 mm^2^ for the recording and stimulating electrodes and 0.476 mm^2^ for the blocking electrodes. The 1.8 mm distance between the stimulating and recording pairs was used for conduction velocity calculations. A custom flex cable was attached to the contact pads for connection to the stimulation and recording equipment.

#### Chronic array

For chronic tumor progression studies, a two-electrode cuff was used with inner diameter of 1145 µm, lead-length of 28.7 mm and electrode surface area of 0.886 mm^2^. Fine wire leads were attached to the cuff contact pads and encapsulated in biocompatible UV-curing epoxy. The leads were connected to a custom printed circuit board housed within a custom 3D-printed intrascapular port. Two hearing aid batteries placed within the port were used to power KHFAC delivery, negating the need for tethering.The port also incorporated a silicone mesh to support tissue ingrowth and stabilization on the interscapular region of the mouse . The assembled device was sterilized using ethylene oxide before implantation.

### In vitro voltage transient measurement

To reproduce the voltage transients that were observed in vivo, a shoulder port with intact circuitry was used in an in vitro test circuit. The port was connected to a series load that comprised two wires immersed in saline to represent the electrodes, a fixed 220 Ω resistor, and a variable resistor (*R*_var_) to simulate changes in tissue resistance. The voltage across the complete load (*V*_total_) was recorded as *R*_var_ was increased. The voltage across the 220 Ω resistor (*V*_R_) was measured simultaneously, allowing current through the circuit to be calculated using Ohm’s law (*I* = *V*/220 Ω; Supplementary Figure 2B-C).

### Mice and ethics

Female C57BL/6J mice, aged 6-8 weeks (Monash Animal Research Platform) were used. All procedures were conducted in accordance with protocols approved by the Institutional Animal Care and Use Committee (Monash Institute of Pharmaceutical Sciences Animal Ethics Committee, 41410, 49933), and complied with the Australian Code for the Care and Use of Animals for Scientific Purposes (National Health and Medical Research Council of Australia) and the Prevention of Cruelty to Animals Act (1986).

### Acute characterization of pancreatic KHFAC nerve block

The KHFAC nerve block was validated in a series of anesthetized non recovery experiments (n=4). Mice were anaesthetized with inhaled isoflurane (3% induction, 2-3% maintenance) and the pancreatic nerve and superior mesenteric artery were exposed via a midline incision along the linea alba. The muscles were retracted using stay-sutures and the organs were retracted using gauze wetted with sterile saline to visualize the nerve. A six-electrode cuff was positioned around the pancreatic nerve and artery (Figure 1A). The cuff was secured using a buckle mechanism and Kwik-Sil (World Precision Instruments), and tissue desiccation prevented using paraffin oil.

Stimulating and blocking waveforms were delivered using a Model 3800 stimulator with two Model 3820 stimulus isolation units operated with AC-coupling enabled to prevent DC charge build up (A-M Systems). The stimulating electrodes delivered charge balanced biphasic square pulses at 10 Hz, with a pulse width of 200 µs and interphase interval of 100 µs, over peak current amplitudes of 0-2000 µA with intervals of 50-200 µA (Figure 1B). Cathodic- and anodic-first pulses were both tested. The results from the cathodic first pulses are presented. The blocking electrodes delivered a continuous charge-balanced biphasic square waveform at peak amplitudes of 0-2000 µA and frequencies of 1.25-25 kHz. Each stimulus condition was repeated 100 times, and the recorded responses averaged to reduce noise.

Signals from the recording electrodes were sampled at 50 or 100 kHz, amplified 100-fold, band-pass filtered from 0.1 to 20,000 Hz using a Model 1700 amplifier, and digitized using a USB-1608FS-Plus data acquisition device. A PicoScope 4444 was used to monitor stimulating and blocking electrode voltages and the amplifier output during experiments. Synchronization pulses generated by the stimulator were recorded with each stimulation pulse and used to align evoked responses during analysis.

### ECAP processing

To reduce the blocking artefact, recordings were filtered using a 200th-order FIR filter with nominal cutoff frequencies of 1-500 Hz, applied bidirectionally using MATLAB’s filtfilt function. Identical processing was applied to recordings acquired with and without KHFAC using a custom MATLAB script. The filtering procedure was validated by confirming recovery of an ECAP signal added to a recording containing a 2.5 kHz blocking artefact, and by confirming that ECAPs remained detectable in recordings without KHFAC. Synchronization pulses were detected using the MATLAB “findpeaks” function, and recordings were segmented into 50 ms epochs following each synchronization pulse. 100 epochs were collected for each stimulus condition and the mean taken. ECAP amplitude was determined by first finding the maximum of the signal from 2.5–8 ms (p1) and then finding the minimum of the signal following the peak from 4–8 ms (n2). ECAP amplitude was calculated as the peak-to-peak difference between the maximum signal amplitude within 2.5–8 ms (p1) and the subsequent minimum within 4–8 ms (n2), expressed as p1–n2 (Figure 1C and Supplementary Figure 1A).

As ECAP amplitude fluctuated over the 5-hour experimental window (Supplementary Figure 1B), amplitudes were normalized to facilitate comparisons across time and between mice. ECAP amplitudes recorded during block were expressed as a percentage of the largest ECAP amplitude in the subsequent ‘no block’ recording. Within each ‘no block’ recording, amplitudes were expressed as a percentage of the largest ECAP amplitude in that recording.

### Device implantation, tumor cell injection surgery and tumor imaging

Mice were anaesthetized using 2.5% isoflurane and the pancreatic nerve and superior mesenteric artery exposed through a midline abdominal incision. The two-electrode KHFAC cuff was positioned around the pancreatic nerve and superior mesenteric artery and secured. Fine wire leads were tunneled subcutaneously to the dorsal interscapular region, where they connected to the implanted circuit and external access port. During the same procedure, 2.0 x 10^5^ KPC tumor cells (ATCC) in 15 µl of Matrigel in PBS (3:2), stably transduced with a lentiviral vector containing codon-optimized firefly luciferase-mCherry under the control of the ubiquitin-C promoter as previously described (*30*, *31*), were injected into the head of the pancreas. Longitudinal tumor growth was assessed using bioluminescence imaging under 3% isoflurane anaesthetic every 2-4 days with measurements log₁₀-transformed before statistical analysis (*32*, *33*). Bioluminescence was determined as the mean bioluminescent signal from two consecutive images over a region of interest placed over the abdomen. Mice that did not receive an implant (the no device group) underwent surgery for tumor cell injection only.

For experiments without chemotherapy (Figure 2), data were pooled from two independent experiments. Mice in one experiment received intraperitoneal saline (0.9%) whereas mice in the other experiment received no saline. For experiments with gemcitabine, tumor bioluminescence was normalized to day 4, immediately before the first chemotherapy administration, to assess subsequent changes in tumor burden during the period of systemic treatment. Gemcitabine (Sigma; 100 mg/kg) was administered by intraperitoneal injection on days 4, 8, and 12. (*34*, *35*).

### KHFAC delivery

Mice were randomly allocated to KHFAC or sham groups at the time of surgery. All mice underwent the same surgical procedure, including implantation of a nerve cuff and intrascapular port. In the KHFAC group, the port contained a printed circuit board (PCB) designed to deliver KHFAC at 2.5 kHz and 1.5 mA, based on parameters established in the acute electrophysiology experiments. Treatment commenced on day 2 after implantation, when batteries of equal weight were inserted into the ports of both groups. Sham ports did not contain a PCB and therefore mice in the Sham group did not receive KHFAC. KHFAC was continuously delivered until mice were humanely killed via cervical dislocation or CO2 at the experiment endpoint.

At each bioluminescence imaging session, voltage waveforms were recorded across the implanted cuff electrodes to assess the electrical performance of the device during chronic KHFAC delivery. These measurements did not provide a direct measure of nerve conduction block. A second custom circuit board was inserted into the port to allow connection of a passive differential probe across the implanted electrodes, and waveforms were visualized and recorded using a PicoScope 4444 with PicoScope 7 software. Voltage waveforms could not be recorded at some time points due to failure of the custom circuit board used for measurement, resulting in missed electrical recordings.

### Immunostaining

For wholemount immunofluorescence staining (Supplementary Figure 1C), the whole pancreas attached to the pancreatic nerve, adjacent artery and previously implanted cuff was resected and fixed in 4% PFA at 4°C overnight. Tissue was stained and cleared using a modified AdipoClear method. Briefly, tissue was dehydrated in methanol series, delipidated in dichloromethane, washed in methanol, and bleached in 5% H_2_O_2_ overnight, prior to rehydration, as described (*36*). Tissue was then incubated overnight in permeabilization buffer (0.2% Triton X-100, 10% DMSO, 10mM EDTA in PBS, pH 8), followed by overnight incubation with blocking buffer (0.2% Triton X-100, 10% DMSO, 5% normal serum in PBS). Tissue was incubated with primary antibodies (rat anti-CD31, clone MEC13.3, 1:100, Biolegend; rabbit anti-tyrosine hydroxylase, clone AB152, 1:1000, Millipore) in PTxwH buffer (0.2% Tween 20, 10ug/mL heparin, in PBS) with 5% serum and 0.1% sodium azide for 7 days, washed in PTxwH buffer, and incubated with secondary antibodies (goat anti-rat AF488; goat anti-rabbit AF647; both 1:500) in PTxwH buffer. Tissue was then washed in PTxwH buffer, and dehydrated in a graded methanol series. After an overnight incubation in 100% methanol, tissue was further delipidated in dichloromethane/methanol (2:1) for 3h followed by fresh dichloromethane 3 times for 30 min each. Tissue was cleared in ethyl cinnamate overnight and stored in ethyl cinnamate until imaging by lightsheet microscopy using Ultramicroscope Blaze (Leica).

### Statistical Analyses

Unless otherwise stated, statistical analyses were performed using GraphPad Prism (version 11.1.0). All statistical tests were two-tailed, with statistical significance defined as *P* < 0.05. Data are presented as mean ± standard error of the mean (SEM), unless otherwise indicated. Sample sizes, statistical tests, and experimental conditions are reported in the corresponding figure legends.

Repeated measurements within animals were analyzed using mixed-effects models fitted by restricted maximum likelihood (REML), or repeated-measures ANOVA with Geisser-Greenhouse correction, as appropriate. Mixed-effects models were used to account for repeated observations within animals across different experimental conditions, including stimulation currents and KHFAC delivery conditions in the electrophysiology experiments, and where the number or timing of observations differed between animals. The factors included in each analysis are described in the corresponding figure legends.

Comparisons of bioluminescence measurements at individual time points were performed using two-tailed lognormal Welch’s *t*-tests. Results are reported as ratios of geometric means with 95% confidence intervals where appropriate. Differences in maximum body weight loss between groups were assessed using two-tailed exact Mann-Whitney *U* tests. Associations between body weight loss, electrical measurements, and tumor bioluminescence were examined using linear regression.

## Acknowledgments

This work was supported by: Medicine/Science Grant from The CASS Foundation (Contributing to Australian Scholarship and Science)

The Graeme Clark Institute for Biomedical Engineering, The University of Melbourne (Proof of concept funding scheme).

## Author contributions

Conceptualization: E.K.B, E.J., E.K.S.

Methodology: E.K.B, A.C., L.M., S.M., R.G., E.T., L.C., T.B., D.K., R.S., J.P.S., J.A.M., S.P., E.J., E.K.S.

Investigation: E.K.B, A.C., S.M., R.G., E.T.

Data analysis: E.K.B, L.M., J.P.S.

Visualization: E.K.B, L.M.

Supervision: B.W., J.P.S., J.A.M., E.J., E.K.S.

Writing - original draft: E.K.B, L.M., E.K.S.

Writing - review & editing: E.K.B, A.C., L.M., S.M., R.G., E.T., L.C., T.B., D.K., R.S., J.P.S., J.A.M., S.P., E.J., E.K.S.

Funding and administration: E.K.B, B.W., E.J., E.K.S.

## Supplementary figures

**Figure. S1.**
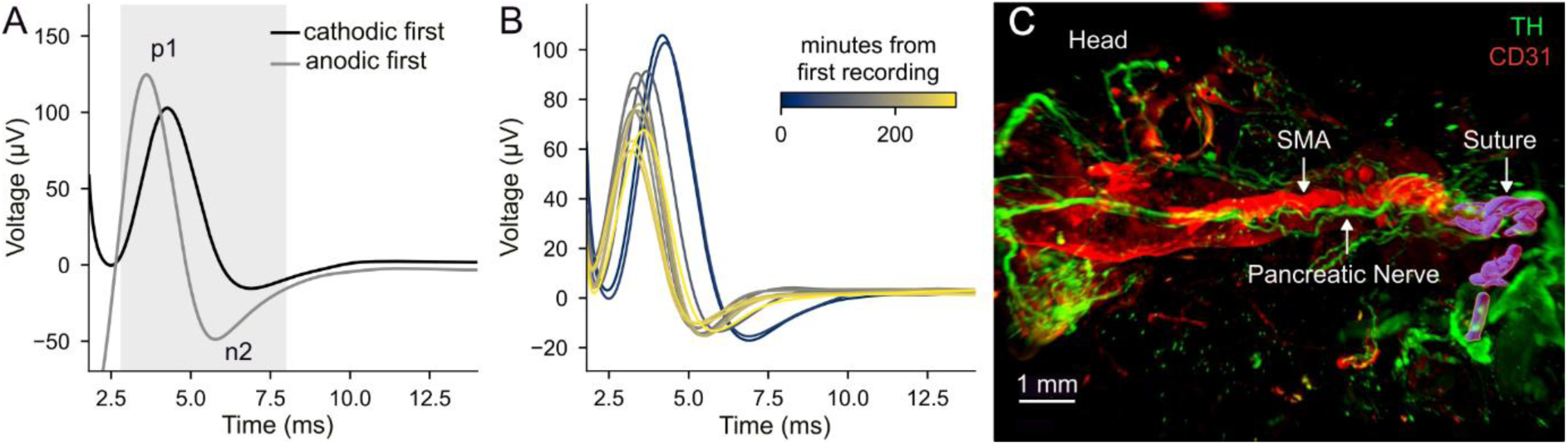
Characterization of evoked compound action potentials in the pancreatic nerve. (A) Representative evoked compound action potentials (ECAPs) recorded following stimulation with cathodic-first and anodic-first charge-balanced biphasic current pulses (1000 µA). *p1* and *n2* indicate the positive and negative peaks used to calculate ECAP amplitude. Reversing stimulus polarity altered the stimulation artefact but not the polarity of the ECAP. (B) ECAP recordings obtained under no-block conditions over a five-hour window, showing a progressive reduction in amplitude and shift towards shorter latencies. Traces are shown in chronological order as indicated by color bar. (C) Immunohistochemical staining of tyrosine hydroxylase (TH) and CD31 to identify the pancreatic nerve and adjacent vessel. The SMA and associated pancreatic nerve course towards the pancreatic head in the foreground, while the pancreatic tail extends away from the viewer into the image plane. The purple indicates a suture which was tied around the SMA and pancreatic nerve for localization during imaging.

**Figure. S2.**
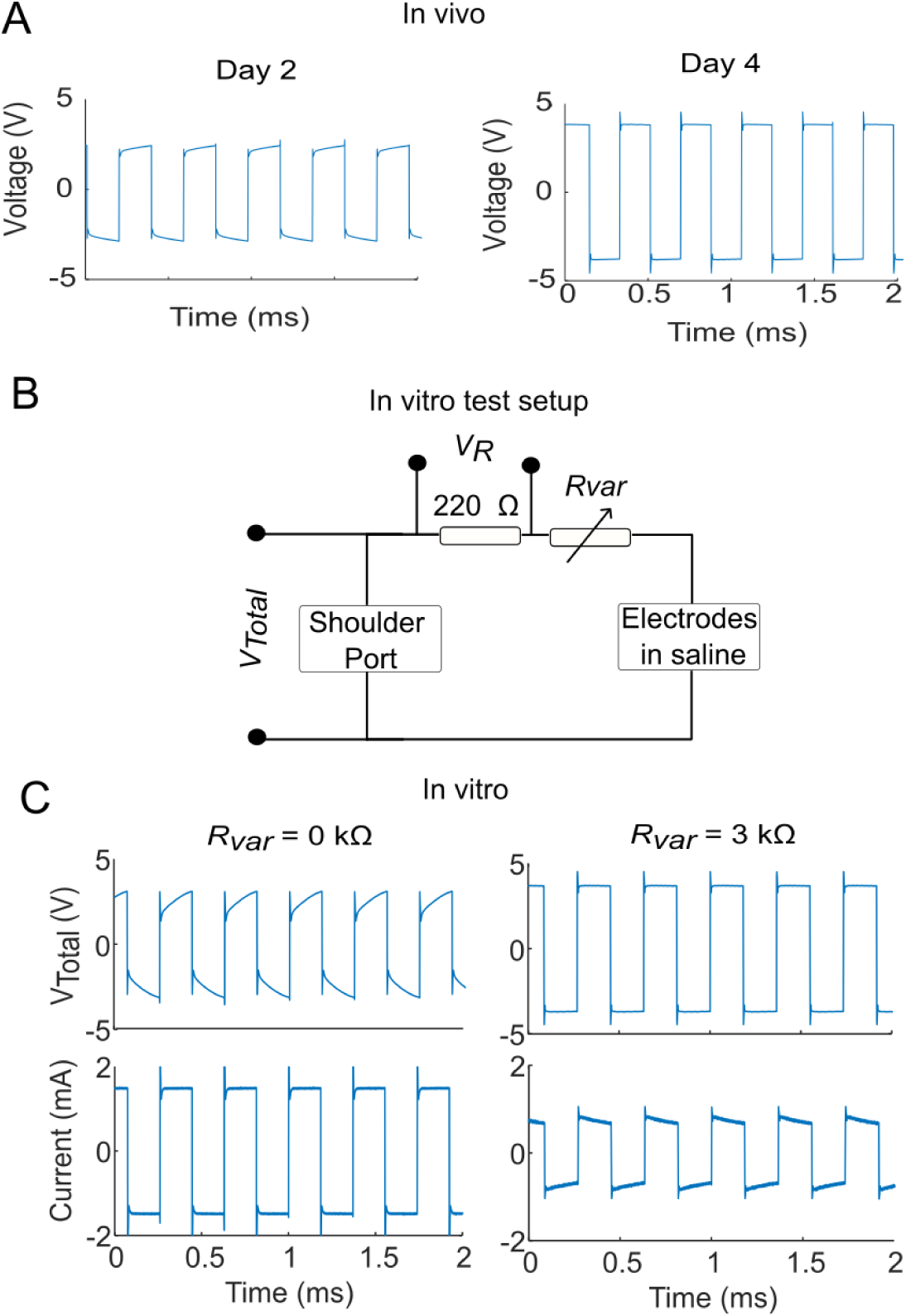
Electrical performance of the implanted device. (A) Representative voltage waveforms recorded across the implanted electrodes on days 2 and 4 after implantation, illustrating changes in waveform shape during chronic KHFAC delivery. (B) Schematic of the saline bench-testing circuit used to investigate the relationship between waveform shape and delivered current. (C) Voltage waveforms recorded across the circuit (top) and corresponding delivered current (bottom) as resistance was varied.

